# Could allometric constraints on fertility explain the Great Silence?

**DOI:** 10.64898/2026.11.26.769409

**Authors:** Chris T. Bauch

**Affiliations:** Department of Applied Mathematics, University of Waterloo

## Abstract

Despite decades of search in a vast and ancient universe, we have not detected any signs of extraterrestrial intelligence. On the Kardashev scale, a Type 1 civilization can harness the power of a planet, whereas a (more easily detected) Type 2 civilization can harness the power of a star. We hypothesize that allometric theory–the study of scaling properties that relate organism traits–may help explain part of this “Great Silence”: the absence of high-power technosignatures. We extrapolate from previous findings showing how fertility plummets with rising metabolic and extra-metabolic power consumption according to a power law, from the smallest mammals to modern countries. We also develop a population dynamic model to explore scenarios. If this power law reflects an allometric constraint, it offers not only an empirically grounded way to explore potential extraterrestrial population dynamics, but also to assess implications for humanity’s fertility crisis and the likelihood that humans could reach Type 1. The models suggest that Earth-like extraterrestrials would require lifespans of 7,500 Earth years (best case) to infinite (worst case) to reach Type 2. Humans would need lifespans of 200 years (best case) to infinite (worst case) to reach Type 1. We also discuss how allometric scaling might be combined with direct planetary observations to bound the organismal traits of life on exoplanets. Relevance to earthly concerns is often rightly invoked as a rationale for doing space science. Allometric theory may provide a common framework for thinking about SETI, astrobiology, and Earthly concerns like the fertility crisis.

## Introduction

A multitude of variables can influence whether life will evolve on a planet (1) and still further factors determine whether such life will become intelligent and develop the means and interest to communicate with other civilizations, or at least be detectable (2, 3). The ‘Great Silence’ asks the question: given the inconceivably large number of planets and moons in the universe where intelligent life could evolve, why haven’t we detected it yet? (4). The Fermi paradox asks the closely related question of why extraterrestrials haven’t yet reached Earth (5, 6).

A civilization that can harness more power is thought more likely to be detected, either because it can send out more powerful signals (7) or because signatures of its technological activity are more obvious (8, 9). The Kardashev scale provides a useful classification system to inform thinking about power usage and the Great Silence. It divides civilizations according to their power capacity into Type 1, 2 and 3 civilizations, which can harness the power of a planet, star and galaxy, respectively (7, 10, 11). Human civilization is at approximately Type 0.7, or 70% on the way to reaching Type 1 status on a logarithmic scale (12). Since a Type 2 civilization could harness the energy of an entire star (through a Dyson sphere or Dyson swarm, for instance), the probability of detecting a given Type 2 civilization is probably higher than the probability of detecting a given Type 1 civilization, although Type 1 civilizations may be more abundant (7, 8).

Dozens of hypotheses about the Great Silence have been advanced (4, 5). Some hypotheses about the Great Silence invoke the physical constraints that limit interstellar communication (8, 13). Others consider forces that shape the extraterrestrial civilizations and that may limit their abundance or lifespan, or whether they choose to communicate with us (14). For instance, some research uses game theory to analyze whether attempting to initiate contact makes strategic sense to an alien civilization (15). Others invoke artificial intelligence, which might act as a “Great Filter” that cuts technological civilizations short (16), or might supplant biological civilizations with post-biological ones whose activities and signatures differ from those we search for (17). It is often assumed that extraterrestrial civilizations necessarily grow exponentially and without bound, but this is an *ad hoc* assumption (18) and some hypotheses question it. The “sustainability solution” to the Fermi paradox postulates that Type 2 civilizations are rare because civilizations must limit themselves to Type 1 if they are to avoid being destroyed by the environmental feedbacks caused by excessive energy consumption (19–22). Alternatively, birth rates simply may not keep up at a sufficient pace to sustain the civilization indefinitely (22), or urbanized ETI might be restricted through allometric constraints on city size (23).

In this paper, we suggest that allometric theory could also be useful for thinking about extraterrestrial population biology and its relevance to the Great Silence. Allometry refers to the study of the quantitative patterns governing the relationship between organismal body mass, anatomy, physiology, ecology, behavior and other traits (24, 25). For instance, the allometric relationship between an organism’s fertility rate *R* (births per capita per unit time) and its metabolic rate *B* takes the form *R* = *b*_0_ *B*^−1/3^ where the coefficient b_0_ may vary between mammalian orders but the exponent of approximately −⅓ is largely conserved (26, 27). Equivalently, because *B* scales with body mass *M* approximately as *M*^0.75^, the rate of offspring production scales approximately as *M*^−0.25^. This relationship holds across mammals (27–29), and the maximum rate of population increase shows a similar mass exponent in unicellular organisms, ectotherms and endotherms, which differ mainly in the coefficient (30). Empirical mass exponents range from about −¼ to −⅓ depending on taxon and trait (29, 31), or about −0.33 to −0.44 against metabolic rate. Similar power laws are well documented across terrestrial organisms (32), plants included (33–35), though with deviations from the predicted exponents (31, 33). That they arise from constraints on resource distribution networks remains a hypothesis (31), since a power law alone does not identify its mechanism (36), and their extension to extra-metabolic power and to life beyond Earth is untested. One proposed reason that these allometries characterize such diverse species may be related to the fact that organisms have evolved an optimal solution to energy distribution through the body that invokes a fractal, space-filling structure which can be shown to predict the observed allometric scaling exponents (24).

The study of allometric constraints and their theoretical underpinnings was subsequently extended from animals and plants to transportation networks and electrical power grids (37), and have been hypothesized to apply to human fertility (26, 38–41) and especially the effect of extra-metabolic energy consumption on fertility (26). Why should a relationship that arises from the body plans of organisms also apply to the power that humans consume outside their bodies? The highly efficient, fractal structure of circulatory systems is not unlike those of modern transportation networks, water systems or power grids (37, 42). Moses and Brown (26) hypothesized that the infrastructure that delivers extra-metabolic energy, such as pipelines, power grids, roads, is a resource distribution network subject to the same geometric constraints as a circulatory system. This argument can be made without reference to biology: Banavar et al. (37) showed that in any efficient network supplying sites that are distributed through a *D*-dimensional region of linear size *L*, the rate of delivery *B* scales with the number of sites, as *L*^*D*^, whereas the mean distance from the source to a site scales as *L*. If resources move through the network at a speed that does not depend on its size, the delivery time therefore scales as *L*, and hence as *B*^1/*D*^, and any rate that is limited by delivery time scales as *B*^−1/*D*^. For a network that fills three dimensions, the delivery time scales as *B*^1/3^ (Equation 4 of ref. 26), which gives the exponent of −⅓ for biological rates.

The universality of allometry means it might be applicable to astrobiology. If the scaling exponent depends on the geometry of energy distribution and not on biochemistry, physiology or culture (24), then it should hold beyond Earth. Since extraterrestrial civilizations must also overcome challenges such as using networks to distribute power, these allometric constraints on efficient distribution of power across a network might also apply to Type 2 civilizations harnessing power from a Dyson sphere or Dyson swarm. Moreover, fractal-like distribution networks have evolved independently in different branches of the evolutionary tree, unlike the genetic code for instance (24, 37). The observation of convergent evolution of fractal-like distribution networks, together with the theoretical justification for space-filling fractals being optimal distribution systems, gives reason to believe that allometric constraints might also characterize multicellular extraterrestrial organisms and their civilizations. The potential for allometric constraints on extraterrestrial fertility is particularly relevant to the Great Silence. Here, we address the following research questions. What are the potential implications of allometric constraints on fertility and power consumption on the feasibility of a civilization reaching Type 2 on the Kardashev scale? What are the implications of the same allometric framework for the fertility crisis in contemporary human populations and for whether humanity could eventually reach Type 1 on the Kardashev scale?

### Fertility and power across orders and countries

Fertility in humans--ranging from hunter-gatherers to today’s countries--appears to be governed by a similar power law dependence that governs fertility of non-human primates and mammals of other orders (26; reproduced in Figure 1). Human populations with a higher total power (including both metabolic and extra-metabolic consumption in humans beyond the hunter-gatherer stage) have fewer offspring according to a power law relationship that approximately follows *R* = *b*_0_ *B*^−1/3^, although the exponent diverges from the −⅓ prediction for the pooled fit to non-human primates + countries (Figure 1, Table S1). If *B* is the per-capita power consumption of a society, parents invest in each child in proportion to that consumption, and the time and infrastructure needed to acquire those resources grow as *B*^1/3^ so that the number of children that parents can provision declines as *B*^−1/3^.

**Figure 1.**
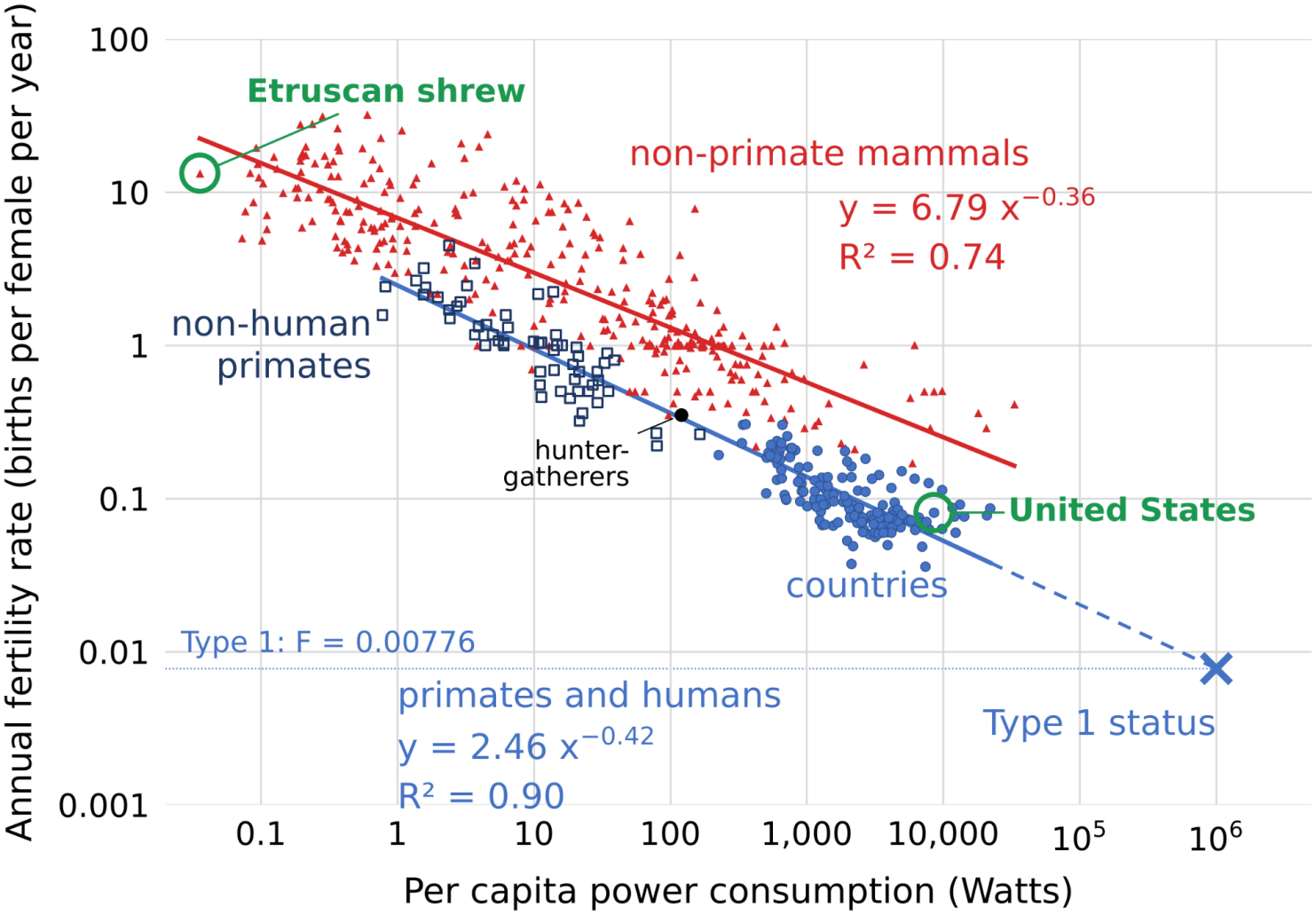
Fertility declines with per-capita power consumption as a power law, from the smallest mammals to the richest countries. Red triangles: non-primate mammals. Open squares: non-human primates. Black dot: hunter-gatherers. Blue dots: countries in 2023. Lines are ordinary least-squares fits on log-log axes: non-primate mammals (red) and non-human primates, hunter-gatherers and countries pooled (blue). The dashed blue line extrapolates the pooled fit to a Kardashev Type 1 civilization (10^6^ W per capita); the dotted line marks the corresponding fertility. Extrapolated further to Type 2 (10^16^ W per capita), which lies beyond the range plotted, the same fit gives a fertility of 5.3 × 10^−7^ births per female per year. Green circles highlight the United States and the Etruscan shrew. Data sources (48–53) and methods are given in the Supplementary Appendix.

Alternative explanations for the modern fertility crisis include wider access to contraception and family planning, the education of women and their participation in paid work, and the rising cost of raising children, together with changing values and the postponement of childbearing (43, 44). These demographic explanations are not necessarily in contradiction with allometric explanations. On the one hand, per-capita power consumption is correlated with income, education and urbanization, and thus some may regard it as a proxy for this bundle of changes and not as an isolated cause. On the other hand, demographic explanations might represent the proximate causes of the drop in fertility (the “how?”), rather than the ultimate cause (the “why?”), which might be some combination of how evolutionary drivers manifest in modern humans (45) and allometric constraints. An argument solely based on demographic explanations that are specific to humans must itself explain why fertility declines with power consumption in a very similar pattern as we observe for other species (Figure 1). And, the decline in fertility in human populations–across diverse cultures, economic systems, and political systems and across multiple decades (26, 39)–is striking, and is consistent with a universal mechanism. Hence, we favor the approach of making a distinction between proximate and ultimate causes.

However, a quantitative allometric theory of the role of extra-metabolic power consumption in human fertility is lacking, and researchers in demography have brought forth arguments to question whether a permanent transition to lower fertility as predicted by the −⅓ scaling exponent is inevitable for humans, as the UN predicts a population peak of about 10.3 billion in the mid-2080s (46, 47). Despite this, the possibility that allometric scaling is universal is worth studying, and a demonstration of how it might be incorporated into thinking about the Great Silence is useful. Policy, economics, and cultural differences may cause countries to vary along the vertical direction of Figure 1, but if allometric constraints can explain even a relatively small amount of *R*^2^ variation across a large number of system scales, this would be useful information. Our objective in this paper, though, is not to develop that theory but to extrapolate from the empirical observations that fertility and power consumption appear to follow a power law, and to explore what would follow if that relationship continued to hold at higher levels of power consumption.

The relationship between fertility and total power consumption applies across 6 orders of magnitude from the smallest mammals to the most power-intensive countries. A mere 3 orders of magnitude separates modern countries from Type 1 status (Figure 1). The very low fertility rate implied by the extrapolation implies that the death rate would also have to be very low, in order to sustain the population at a size where its Type 1 status could be maintained indefinitely. This extrapolation runs far beyond the range of the data, by 3 orders of magnitude for Type 1 and 13 for Type 2, so what follows is conditional: it describes what would happen if the relationship continued to hold, and is not a forecast. If the extrapolation from modern countries to Type 1 holds, a back-of-the-envelope calculation can be made. For a Type 1 civilization with a population of 1 billion individuals, fertility per female per year would drop to 3.0 x 10^−3^ and thus maintaining Type 1 status would require a lifespan of 673 years. A corresponding extrapolation of the fit to Type 2 status for the same population size shows that fertility per female per year would drop to 2.0 x 10^−7^ and thus maintaining Type 2 status would require a lifespan of 9.9 million years (Table S2 gives results for other population sizes).

Hence, reaching either Type 1 or 2 status at human-like parameters would require a dramatic decline in the death rate that mirrors the decline in fertility. This may not be achievable, since lifespans beyond 125 years may not be possible anytime soon (54); fertility in humans responds more elastically to per-capita energy consumption than the death rate (40), and improving lifespan by reducing deaths due to age-related disease will not prevent deaths due to accidents or violence, which may not decline enough with growing power consumption (55).

### Baseline population model

However, this back-of-the-envelope calculation requires *ad hoc* assumptions about the population size. We can use a population model to refine these estimates, generate population size as an output, and better understand the population, fertility, and energetic trajectories on the way to Type 1 or Type 2 status. From Figure 1 and ref. 26, we assume that annual fertility *F* depends on per-capita power consumption as

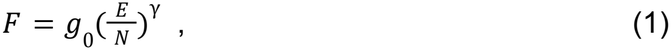

where *E* is total energy consumption, *N* is the population size, γ is the scaling exponent and *g*_0_ is a scaling coefficient. *E* varies with *N* according to the relationship

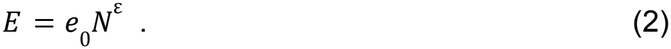

where ε is the scaling exponent and *e*_0_ is a scaling coefficient. A birth/death model tracks the population size as it depends on the fertility rate *F* and the death rate δ

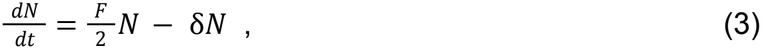

where *F*/2 occurs because half of the population is female and we note *L*=1/δ is the approximate lifespan. Substituting the first two equations gives our baseline model

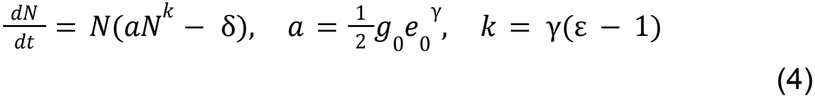

which has the solution

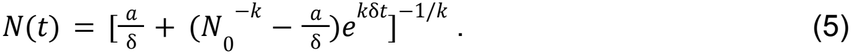

The equilibrium population size and the per-capita power at equilibrium are

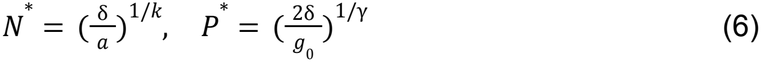

and equilibrium total power is *E*\*=*N*\**P*\*. Lifetime offspring per female, *F*/δ, equals exactly 2 at every equilibrium because the model has no mortality before reproduction; departures from 2 occur only while the population is moving towards *N\**.

The per-capita power consumption at equilibrium depends on neither nor ε: it is the power at which per-capita births equal deaths. When fertility declines with per-capita power (γ < 0) and energy use is superlinear in population size (ε > 1), the population size and power consumption converge to a stable state (Figure 2). Increasing population size increases energy consumption (through increased number of individuals, plus net effect of new technologies) while increasing energy consumption suppresses birth, in turn, and thus population size unless death rates decline faster. Today’s lifespan of 73 years leaves the equilibrium population about 600 times below what is needed to reach Type 1 status.

**Figure 2.**
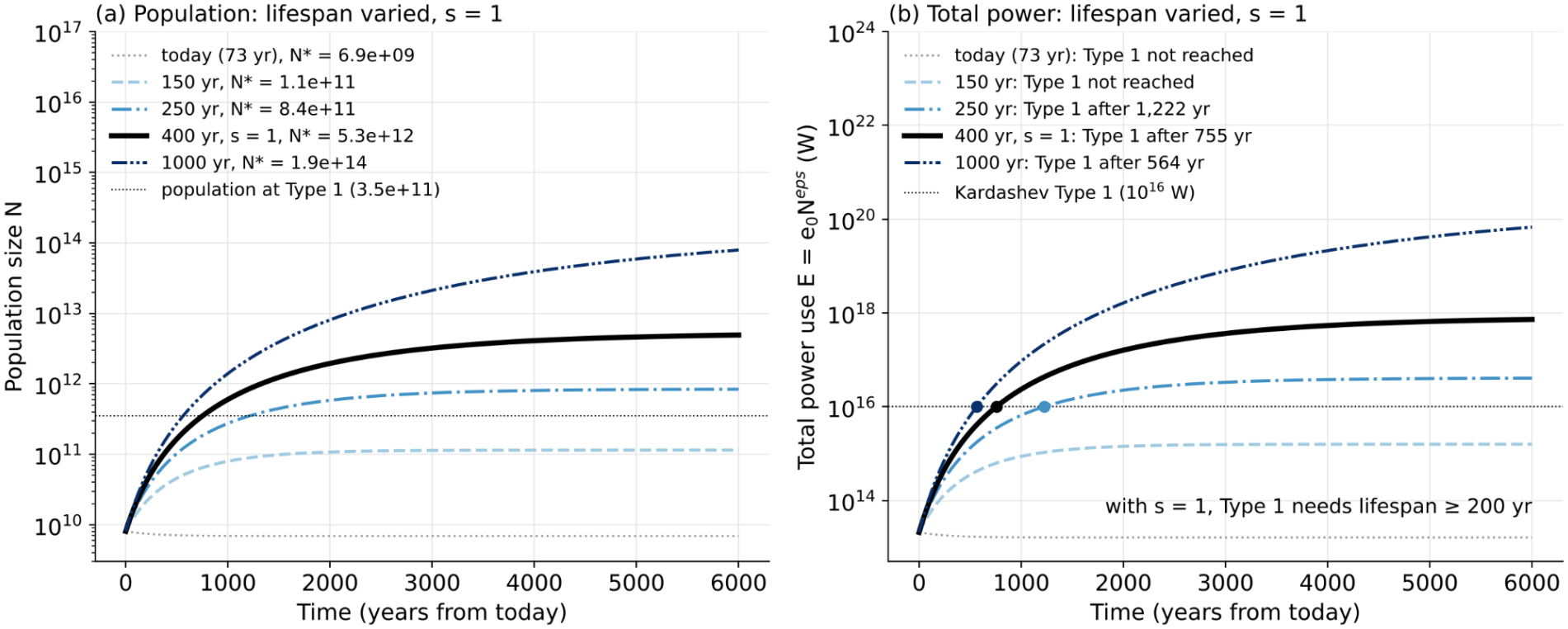
In the baseline model, a longer lifespan raises the population and its power consumption, but Type 1 status requires a lifespan above about 200 years and takes centuries to reach. All runs start from the present-day world, with lifespan raised at time zero to 150, 250, 400 or 1000 years (s = 1 in the model variant, which is equivalent to the baseline model). Grey dotted line: today’s lifespan of 73 years. (a) Population size. Dotted line: the population at which total power reaches Type 1 at 10^16^ W (3.5 × 10^11^). (b) Total power use. Dotted line: Kardashev Type 1 (10^16^ W); dots mark when each run reaches it.

How far would the death rate have to fall for the equilibrium to reach Type 1 status? Figure 2 shows what happens when the lifespan of the present-day world is extended at time zero, with all other parameters held at their baseline values. A longer lifespan raises both the population size (Figure 2a) and its total power consumption (Figure 2b): births now have to balance a lower death rate, so the population grows until its per-capita power consumption has risen far enough to bring fertility down to match. Type 1 status is reached once lifespan exceeds roughly 200 years, and the same calculation for Type 2 (10^26^ W) gives a lifespan of roughly 7,500 years. Even then, the approach is slow: none of the lifespans shown reaches Type 1 in less than about five centuries.

A more complete model could also capture how the death rate δ changes with power consumption (39, 40) although, as noted in previous paragraphs, it appears to depend less strongly on power consumption than fertility does (40, 54, 55). We also note that when energy use is sublinear in population size (ε < 1, the Malthusian scenario), the population is unstable and it can either explode exponentially, or die out (Figure S1). Human populations appear to be superlinear, on average, with episodes of sublinearity (38). Thus, intermittent sublinearity may provide one means of escape from low population traps.

### Variant model

The baseline model is optimistic in one important respect. The coefficient *g*_0_ was estimated from present day populations and it combines two things: how often females give birth during their reproductive years, and what fraction of their life those reproductive years make up. According to the baseline model, in a population with a longer lifespan (lower δ), it is implicitly assumed that a female who lives twice as long will have twice as many children. However, the reproductive span is limited and should not automatically grow with increasing lifespan. To capture this, we let the reproductive timespan scale with lifespan *L* as (*L*/*L*_ref_)^s^, where *L*_ref_ = 73 years is today’s lifespan and δ_ref_ = 1/*L*_ref_. The fertility coefficient then depends on the death rate as

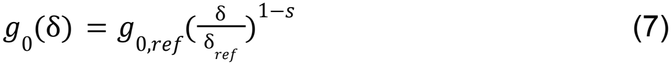

The reproductive-span scaling *s* runs from 0 to 1. When *s* = 0, the reproductive span is fixed in years even as lifespan increases. When *s* = 1, the reproductive span grows in proportion to lifespan and the baseline model (Equation (4)) is recovered. Intermediate values represent a partial extension of the reproductive years. Replacing *g*_0_ by *g*_0_(δ) in Equation (6), the per-capita power at equilibrium becomes

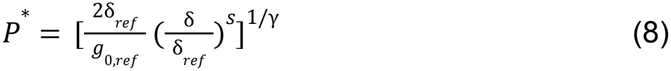

with *N*\* and *E*\* following as before. This equation shows why the parameter *s* matters. Because γ < 0, lowering the death rate raises *P*\*, and with it the equilibrium population size and total power, but only to the extent that *s* > 0. When *s* = 0, the death rate drops out entirely: a longer-lived population settles at the same size and the same power consumption as today’s, whatever its lifespan.

The effect of introducing the reproductive span *s* is to make it much more difficult to achieve Type 1 or Type 2 status for a lifespan of 400 years, which is long enough to reach Type 1 status in the baseline model (Figure 3, thick black line, as in Figure 2). The outcome depends strongly on *s* (Figure 3a, b): the population reaches Type 1 status when the reproductive span keeps pace with lifespan, falls short when it keeps pace only partly, and does not move from today’s equilibrium at all when the reproductive span is fixed (*s* = 0). The equilibrium analysis generalizes this result (Figure 3c). Each line shows the total power at which the population eventually settles, as a function of lifespan. As *s* rises the lines steepen, and the lifespan needed to reach Type 1 falls from thousands of years to a few hundred. The reason can be seen in the number of offspring that a female has over her lifetime (Figure 3d). Immediately after lifespan is extended, females with a longer reproductive span have many more than two offspring over their lifetime, and the population grows. As it grows, per-capita power consumption rises and fertility falls, until lifetime offspring return to the replacement value of two and growth stops. A longer life therefore enlarges the population only by spreading a low annual fertility over more reproductive years.

**Figure 3.**
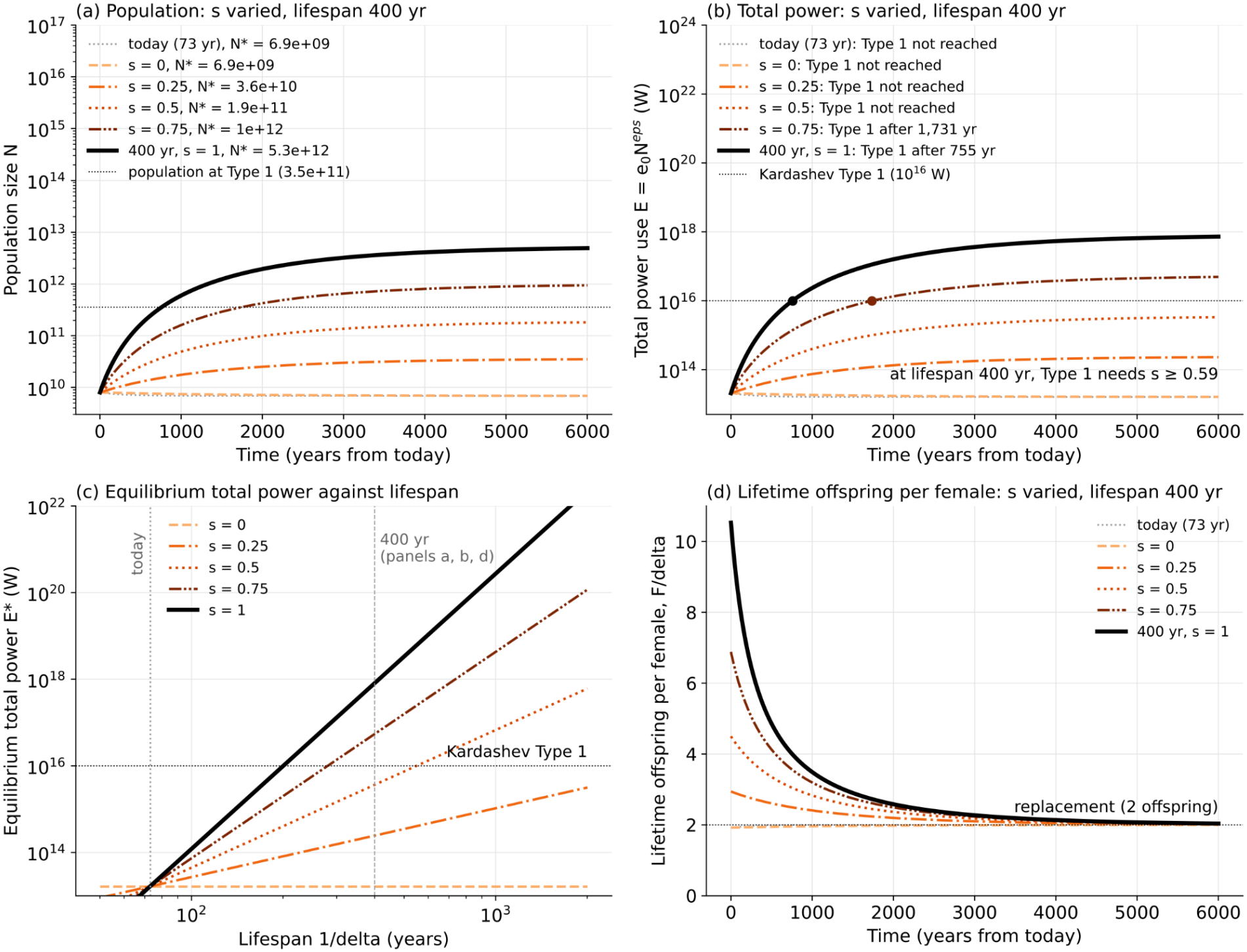
A longer lifespan brings a population to Type 1 status only if the reproductive span lengthens with it. Runs as in Figure 2, with lifespan raised to 400 years and reproductive-span scaling s = 0, 0.25, 0.5, 0.75 or 1. The thick black line (s = 1) is the same run as in Figure 2. (a) Population size and (b) total power use; dotted lines and dots as in Figure 2. (c) Equilibrium total power E* against lifespan for each value of s. Vertical lines: today’s lifespan and the 400-year lifespan of panels a, b and d; horizontal dotted line: Kardashev Type 1. (d) Lifetime offspring per female, F/δ, for the runs in (a) and (b); dotted line: replacement (2).

### Feasibility of Type 1 for modern humans

How likely is it, then, that humanity reaches Type 1 status? The answer depends on quantities that are uncertain: the relationship between fertility and power is estimated from scattered country data, and the exponent ε differs between countries. We therefore drew many sets of parameter values from their estimated distributions, and asked in what fraction of them the equilibrium total power reaches Type 1 (Methods). The outcomes for combinations of lifespan and the reproductive span scaling factor (*s*) are divided into two regimes: Type 1 status is essentially never reached, and Type 1 is essentially always reached, separated by a narrow band of uncertainty (Figure 4). Present-day humanity lies deep inside the first region, and leaving it requires both a several-fold increase in lifespan and a substantial lengthening of the reproductive span. Moreover, even where Type 1 is reached, the time needed ranges from almost a millennium in the most favorable corner of the plane to 10,000 years or more near the boundary (Figure 4b).

**Figure 4.**
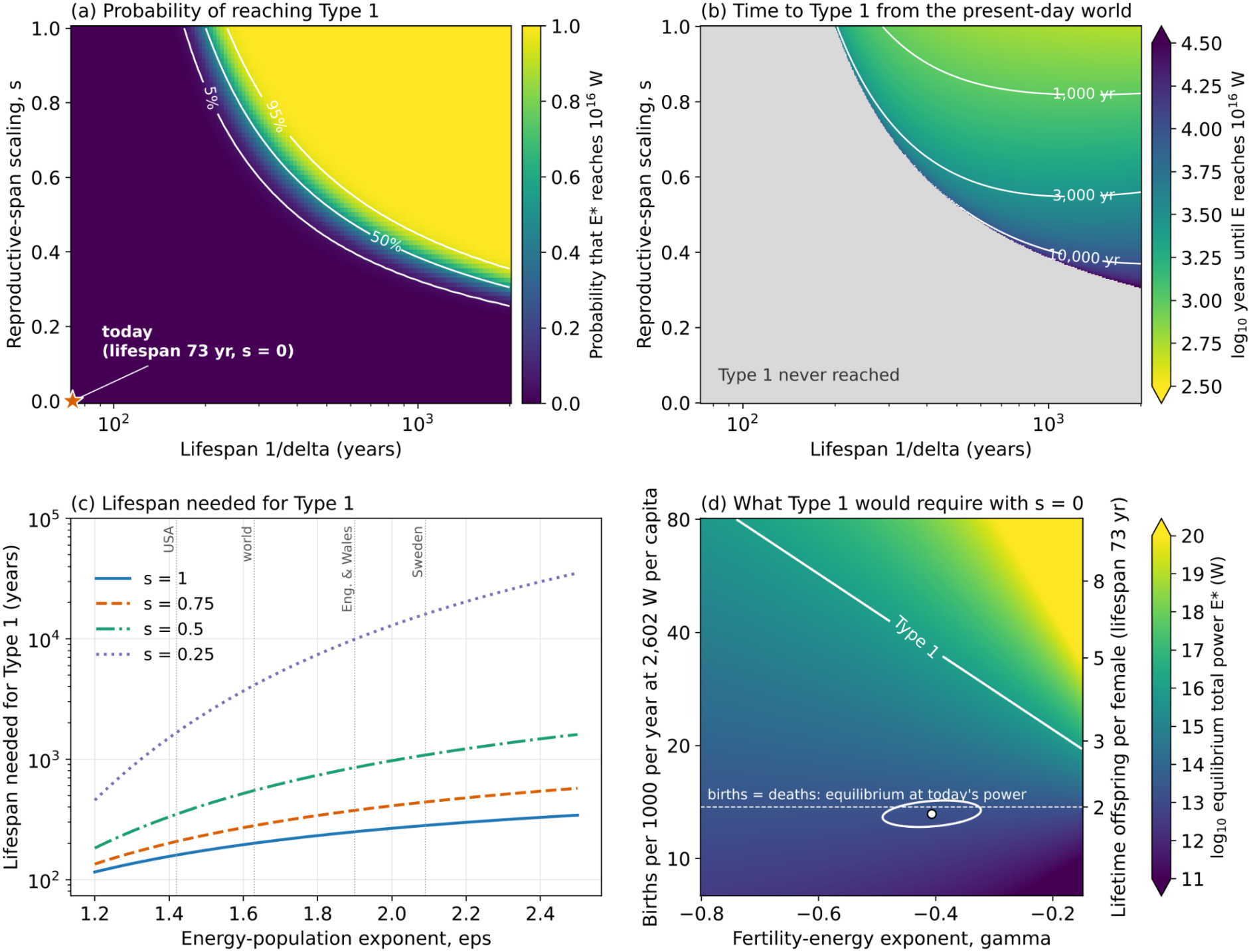
How likely is humanity to reach Kardashev Type 1? (a) Probability that equilibrium total power E* reaches 10^16^ W over lifespan and reproductive-span scaling s, from 4,000 parameter draws. White contours: 5%, 50% and 95%. Star: present-day humanity (lifespan 73 years, s = 0). (b) Years until total power first reaches 10^16^ W, starting from the present-day world. White contours: 1,000, 3,000 and 10,000 years. Grey: Type 1 never reached. (c) Lifespan needed for E* to reach 10^16^ W against ε, for s = 1, 0.75, 0.5 and 0.25. Dotted vertical lines: empirical values of ε (38). With s = 0, Type 1 is not reached at any lifespan. (d) With s = 0: E* over the fertility-energy exponent γ and the birth rate at today’s per-capita power (left axis, births per 1000 per year; right axis, the equivalent lifetime offspring per female). White line: E* = 10^16^ W (Type 1). Dashed line: births equal to today’s deaths. Circle and ellipse: point estimate and 95% confidence region of the 2023 country regression.

These conclusions do not depend on the scaling of population size with energy (ε, Figure 4c): across the empirical values for ε reported for different countries (38), the lifespan needed for Type 1 remains in the hundreds of years when the reproductive span scales fully with lifespan, and rises to thousands of years or more when it scales only weakly. Finally, we asked what it would take to reach Type 1 if the reproductive span stays as it is today (*s* = 0), so that lifespan plays no role and the outcome rests entirely on the relationship between fertility and power (Figure 4d). Type 1 status (white line) would require either birth rates at today’s level of power consumption that are nearly three times those observed, or a much weaker decline of fertility with power; the estimate from present day countries, together with its confidence region, lies far from that line. Thus, according to these models, a population whose fertility declines with power consumption as it does in humans can reach Type 1 status only through a large increase in lifespan combined with a comparable extension of the reproductive span.

## Discussion

Here we hypothesized that if allometric constraints on fertility due to extra-metabolic power consumption apply to human populations on Earth, they should also apply to extraterrestrial populations. And, the resulting limitations on fertility as power usage increases might limit the population size and prevent the species from reaching Type 2 status on the Kardashev scale, or even Type 1. Unless lifespans could be lengthened dramatically, such civilizations might be abundant but would persist at a stable population size too small to produce high-power technosignatures such as waste heat or Dyson structures. Low-power signals such as radio transmissions would remain possible, so this hypothesis can be at most a partial explanation of the Great Silence.

The hypothesis hinges on whether human populations are actually subject to allometric constraints on fertility relating to power consumption. Other limitations apply. Some evolutionary arguments suggest that the decline in fertility might not be permanent, since subgroups that maintain higher fertility could come to dominate a population (46), although this escape requires those groups to maintain high fertility as their own power consumption rises. Our analysis also applies only to biologically based civilizations: machines can consume power without any growth in a biological population, and artificial reproduction could bypass the parental provisioning on which the argument rests. Finally, ours is a minimal model, with a constant death rate, no age structure, a phenomenological treatment of the reproductive span and a cross-country energy scaling applied to a whole civilization. The sensitivity analysis (Figure 4) explores uncertainty in the parameter values, but not in the structure of the model.

A common assumption in thinking about extraterrestrial intelligence is that advanced civilizations can use technology to accomplish anything, which could presumably include solutions to a fertility crisis. Recent work on the Great Silence begins to question this assumption. There may be universal limits to technological development (56), societies may choose not to use technology (57), or advanced civilizations may have no interest in expansion or growth (58). Along these lines, we suggest that evolved populations of extraterrestrial organisms might consist of heterogeneous individuals much like human populations, which are complex adaptive systems characterized by competing priorities, collective action problems, and emergent institutions that shape outcomes (59). As a result, extraterrestrial populations might not be able to set themselves along any given collective path to Type 1 or Type 2.

If allometric constraints on fertility are universal, they might apply to life on exoplanets more generally, with implications for astrobiology as much as for the Great Silence. Allometry can be a bridge joining biological systems with or without complex social structures. This points to a direction for future work: a sufficiently developed allometric theory could be used in combination with data from direct imaging of exoplanets in order to place bounds on the characteristics of life on other planets, or to make probabilistic statements. For Earth populations, it has been shown that temperature and oxygen supply can help constrain body size in ectotherms (60). Similarly, temperature and remotely sensed primary productivity have been combined with metabolic and food web theory to predict marine biomass, production, and body size (61). And temperature and resource availability in freshwater communities are known to influence the slope of the abundance/body size relationship (62). Information collected from exoplanet observation will include variables relating to atmospheric chemical composition and surface pressure, surface temperature distribution, presence of oceans, and instellation (63, 64). Allometry could help us use these observational data to determine bounds for organismal traits such as body mass size distributions and fertility. Furthermore, allometric theory could be assisted by coupling mechanistic general ecosystem models whose individual-level rates follow from metabolic scaling (65), with whole planet geochemical models (66). Together with data on the stellar and atmospheric conditions of an exoplanet, such coupled models could yield probabilistic predictions of body-size spectra, fecundities and the resulting biosignatures that could be tested against observations. A population-energy model could be layered on top of these models to predict civilizational power use and help interpret waste heat technosignatures.

If allometric constraints on fertility are universal, then allometry has the potential to provide a common theoretical framework that unites terrestrial biology, astrobiology and human demography. Because constraints rooted in geometry would apply anywhere, this universality has two consequences. First, it connects astrobiology and SETI to Earthly concerns: the same scaling principles that could bound the traits of life on exoplanets may also help explain the fertility crisis. Second, it implies that the fertility crisis is global in scale and robust to time, place, politics and culture, because its ultimate cause would not be specific to any one society. Thinking about allometric constraints on extraterrestrials may therefore influence perspectives on Earthly problems (67). The Apollo astronauts experienced a psychological transformation when they looked on the Earth from space–the “overview effect” (68, 69). A common allometric framework for fertility may likewise be scientifically transformative: by viewing Earthly problems such as the fertility crisis through the same lens that we apply to life elsewhere, we might improve not just our scientific perspective on them, but also our understanding of ourselves.

## Acknowledgements

CTB is grateful to Madhur Anand for helpful comments on the manuscript. This work was supported by a Natural Sciences and Engineering Research Council of Canada (NSERC) Discovery Grant to C.T.B.

## Use of Artificial Intelligence

Claude was used to write the Python code that generated the figures and tables from the data and models, to draft the Methods section of the Supplementary Appendix, to search literature, and to assist with editing parts of the main text. The author reviewed, checked and edited all AI-assisted outputs and takes full responsibility for the content of the manuscript.

### Data, Materials, and Software Availability

All data analyzed in this study are publicly available from the sources cited in the Supplementary Appendix. The Python code for the analyses, population models and figures, and the spreadsheet of Figure 1 supporting data, have been deposited in Zenodo (https://doi.org/10.5281/zenodo.24555678) (70).

### Author Contributions

C.T.B. designed research, performed research, analyzed data, and wrote the paper.

### Competing Interest Statement

The author declares no competing interest.

## Notes

https://doi.org/10.5281/zenodo.24555678

### Competing Interest Statement

The authors have declared no competing interest.

