## Supplementary Appendix for "Could allometric constraints on fertility explain the Great Silence?"


C.T. Bauch


Supplementary Appendix

### Methods: Fertility and per-capita power

Country data for 2023 were taken from the World Bank's World Development Indicators (WDI; database version of 11 November 2026, accessed 16 November 2026): energy use per capita (indicator EG.USE.PCAP.KG.OE, kg of oil equivalent per year), total fertility rate (SP.DYN.TFRT.IN) and crude birth rate (SP.DYN.CBRT.IN) (1). Regional and income aggregates were excluded, and the 149 countries reporting both energy use and total fertility were retained; major oil- and gas-producing countries were not excluded. Energy use was converted to power using 41.868 GJ per tonne of oil equivalent and a 365-day year, so that 1 kg of oil equivalent per year corresponds to 1.3276 W. Per-capita power was taken as this energy use plus a human metabolic power of 120 W (2), equivalent to about 2,500 kcal per day (3). Annual fertility $F$, in births per female per year, was obtained by dividing the total fertility rate by a 20-year reproductive window (ages 20–40).

Hunter-gatherers were represented by a single point at 120 W and 0.35 births per female per year, the mean birth rate during the reproductive span across 17 natural-fertility populations (4, Table 1). Body mass, litter size and number of litters per year for non-human mammals were taken from Ernest (5), giving 325 non-primate species and 59 non-human primates. For the Etruscan shrew (*Suncus etruscus*), for which the number of litters per year is missing in Ernest (5), we used 3.4 litters per year from the AnAge database (6). It is the smallest mammal in the data set and is highlighted in Figure 1 together with the United States. Annual fertility was computed as litter size × litters per year. Per-capita power for mammals was taken as resting metabolic rate, $P = aM^{b}$ ($P$ in W, $M$ in kg), using the order-specific equations compiled by Peters (7, Appendix IIIa) from Konoplev et al. (8). For orders without an equation of their own (Cetacea, Sirenia, Proboscidea, Macroscelidea and Tubulidentata; 33 species) we used the all-mammal relation $P = 3.89M^{0.76}$ (9), and we applied the equation for higher primates to all primates.

Relationships between fertility and per-capita power were estimated by ordinary least-squares regression of ln $F$ on ln $P$. For non-primate mammals, $F = 6.79P^{-0.358}$ (95% confidence interval of the exponent −0.382 to −0.335; $R^2 = 0.74$; $n = 325$). Because non-human primates and humans belong to the same order, non-human primates, hunter-gatherers and countries were pooled in a single regression, giving $F = 2.46P^{-0.417}$ (95% CI −0.436 to −0.398; $R^2 = 0.90$; $n = 209$). Fitted separately, the exponents were −0.48 for non-human primates (95% CI −0.57 to −0.40) and −0.34 for countries (95% CI −0.39 to −0.28). Because annual fertility is the product of litter size and litters per year, the exponent for non-human primates is the sum of the exponents for these two components (Table S1): litters per year scale with an exponent of −0.36, similar to non-primate mammals and countries, and the steeper overall exponent comes from litter size (exponent −0.13), which declines from twins and triplets in the smallest species to single births in larger ones.

Kardashev Type 1 and Type 2 civilisations (10, 11) were taken to command $10^{16}$ W and $10^{26}$ W respectively, shared in each case among an assumed $10^{10}$ people, giving per-capita powers of $10^6$ W and $10^{16}$ W. Extrapolating the pooled regression yields $F = 0.00776$ at Type 1 (Figure 1) and $F = 5.25 \times 10^{-7}$ at Type 2. If births balance deaths, the per-capita birth rate $F/2$ equals the per-capita death rate $1/L$, so that the lifespan required to sustain the population is $L = 2/F$, or about 258 years for Type 1 and 3.8 million years for Type 2. Table S2 repeats this calculation for other assumed population sizes. This calculation assumes that reproduction continues throughout life. If instead the reproductive span remains at 20 years, lifetime births per female at Type 1 are only $0.00776 \times 20 \approx 0.16$, far below replacement at any lifespan. The calculation also treats population size as fixed, whereas total energy use and population size co-vary. Both limitations motivate the dynamic model described below. All data, unit conversions, regressions and these calculations are provided in the supplementary spreadsheet.

### Methods: Baseline model parameterization

The exponent $\gamma$ and the constant $g_0$ were estimated together by ordinary least-squares regression of ln(crude birth rate per person) on ln(per-capita power) for the same 149 countries. Because the per-capita birth rate in the model is $(g_0/2)P^{\gamma}$, $g_0 = 2 \exp(\text{intercept})$, giving $\gamma = -0.407$ (95% CI −0.474 to −0.339) and $g_0 = 0.645$ ($R^2 = 0.49$). Crude birth rates were used here rather than the total fertility rate used in Figure 1, because $F/2$ in the model is a birth rate per person per year of life. For $\varepsilon$ we used the world estimate of 1.63 (95% CI 1.57–1.69) of DeLong & Burger (12), who also report values of 1.42 for the United States, 1.90 for England and Wales and 2.09 for Sweden, and a cross-country value of 0.75. The constant $e_0$ was calibrated so that $E = e_0 N^{\varepsilon}$ passes through the present-day world, with $N = 8.06 \times 10^9$ (2023 world population; WDI indicator SP.POP.TOTL) at 2,602 W per capita (world energy use in 2023 of 1,870 kg of oil equivalent per capita per year, or 2,482 W, plus 120 W of metabolism). The death rate was set to $\delta = 1/73$ per year, from the 2023 world life expectancy at birth of 73.3 years (WDI indicator SP.DYN.LE00.IN).

The baseline model is the energy counterpart of the model of Bauch (13), in which total gross domestic product (GDP), rather than total power, scales superlinearly with population size and the birth rate declines as a power law of GDP per capita; the two models have the same form, closed-form solution and globally stable equilibrium. An extended version of that model, fitted to data up to 2005 (13), projected 2026 populations of 338.5 million for the United States, 121.3 million for Japan and 69.9 million for metropolitan France (read from Figure 3a of ref. 13), within −1.5%, −1.0% and +4.6% of current estimates (14–16), a mean absolute error of 2.4%, compared with 2.2% for the medium-variant projections of the United Nations that were current at the time (17).

At these values, $N^* = 6.9 \times 10^9$, $P^* = 2{,}360$ W and $E^* = 1.6 \times 10^{13}$ W, about 600 times below Type 1, with a relaxation time of about 285 years (Figure S1). For the other empirical values of $\varepsilon$ above 1, the equilibrium lies between 6.4 and 7.4 billion people. For $\varepsilon = 0.75$ the equilibrium of 12 billion people is an unstable threshold above the present-day population, which therefore declines, and for $\varepsilon = 1$ there is no equilibrium and the population declines exponentially at 0.05% per year. With $e_0$ calibrated as above, total power reaches $10^{16}$ W at a population of

$$N_{T1} = N_{ref} \left( \frac{10^{16}\, W}{N_{ref} P_{ref}} \right)^{1/\varepsilon} \approx 3.5 \times 10^{11}$$

(9)

at a per-capita power $P_{T1} \approx 28$ kW. Because births balance deaths at equilibrium, the equilibrium reaches Type 1 if and only if

$$\delta \leq \frac{g_0}{2} {P_{T1}}^{\gamma}$$

(10)

that is, if the death rate falls below 5.0 per 1000 per year, corresponding to a lifespan of about 200 years (Figure 2).

### Methods: Model variant: lifespan and the reproductive span

The constant $g_0$ estimated from crude birth rates combines births per year of reproductive life with the fraction of life spent reproducing, and it was measured at today's lifespan $L_{ref}$ = 73 years ($\delta_{ref} = 1/L_{ref}$). If the reproductive span scales with lifespan $L$ as $(L/L_{ref})^s$, then Equation (7) of the main text follows, and the equilibrium per-capita power is given by Equation (8), with $N^*$ and $E^*$ following as in the baseline model, with $a$ replaced by $½g_0(\delta)e_0^{\gamma}$. When $s = 0$ (the conservative case), the reproductive span is fixed in years, for example by a finite supply of eggs. Then $g_0$ is proportional to $\delta$, the death rate cancels from both $P^*$ and $N^*$, and extending lifespan leaves the equilibrium unchanged, so that Type 1 is not reached at any lifespan. When $s = 1$ (the optimistic case), the reproductive span grows in proportion to lifespan, $g_0$ is independent of $\delta$, and the baseline model is recovered. Intermediate values, $0 < s < 1$, represent partial extension of the reproductive span, for example through egg freezing. For $s > 0$, the lifespan required for $E^* \geq 10^{16}$ W is

$$L_{T1} = L_{ref}\left(\frac{P_{T1}}{P_{ref}^{*}}\right)^{|\gamma|/s} \tag{11}$$

where $P^*_{ref}$ is the equilibrium per-capita power at $L_{ref}$ (Figures 3 and 4). The simulations in Figures 2 and 3 and Figure S2 start from the present-day world, with the death rate lowered at $t = 0$, and use the baseline parameter values.

To quantify uncertainty in the prospects for reaching Type 1, we drew 4,000 parameter sets. Values of ($\ln(g_0/2)$, $\gamma$) were drawn from the bivariate normal sampling distribution of the crude-birth-rate regression (var[$\ln(g_0/2)$] = 0.0692, var[$\gamma$] = 0.00118, covariance −0.00896), and $\varepsilon$ from a normal distribution with mean 1.63 and standard deviation 0.03, consistent with the confidence interval of DeLong & Burger (12). The probability of reaching Type 1 was estimated as the fraction of draws with $E^* \geq 10^{16}$ W, and the time taken to reach Type 1 from the present-day world was obtained from the closed-form solution at the point estimates (Figure 4). At today's lifespan with $s = 0$ the probability is zero. With $s = 1$ it is 0.49 at a lifespan of 200 years and 1.00 at 300 years, at which Type 1 is reached after about 950 years. With $s = 0.5$ the probability is zero at a lifespan of 300 years and 0.67 at 600 years, at which Type 1 is reached after about 6,300 years. At a lifespan of 400 years, the equilibrium reaches

Type 1 only if $s \geq 0.59$ (Figure 3a, b). With $s = 0$, lifespan plays no role and whether Type 1 is reached depends only on the fertility–energy relation. Figure 4d therefore shows $E^*$ as a function of $\gamma$ and of the birth rate at today's per-capita power (2,602 W) for $\varepsilon = 1.63$, with lifetime offspring per female computed at a lifespan of 73 years and today's death rate of 13.7 per 1000 per year shown for comparison.

All calculations were performed in Python (version 3.7) with NumPy, and figures were produced with Matplotlib.

<u>**Table S1**</u>. Power-law fits of annual fertility $F$ (births per female per year) against per-capita power $P$ (W), of the form $F = cP^b$, estimated by ordinary least-squares regression of $\ln F$ on $\ln P$. The first two rows are the fits shown in Figure 1. The third and fourth rows fit the two components of the pooled data separately. †For non-human primates, annual fertility is the product of litter size and litters per year, so these two rows partition the non-human-primate fit: their exponents sum to −0.481 and their prefactors multiply to 2.90.

| Data set | n | Prefactor c | Exponent b (95% CI) | $R^2$ |
| --- | --- | --- | --- | --- |
| Non-primate mammals (Figure 1, red line) | 325 | 6.79 | −0.358 (−0.382 to −0.335) | 0.74 |
| Non-human primates, hunter-gatherers and countries, pooled (Figure 1, blue line) | 209 | 2.46 | −0.417 (−0.436 to −0.398) | 0.90 |
| Non-human primates only | 59 | 2.90 | −0.481 (−0.567 to −0.396) | 0.69 |
| Hunter-gatherers and countries only | 150 | 1.38 | −0.341 (−0.399 to −0.284) | 0.48 |
| Non-human primates: litters per year† | 59 | 1.85 | −0.355 (−0.433 to −0.277) | 0.59 |
| Non-human primates: litter size† | 59 | 1.57 | −0.126 (−0.174 to −0.079) | 0.33 |

<u>**Table S2.**</u> Annual fertility and the lifespan required to sustain the population, extrapolated from the pooled fit of Figure 1, for Kardashev Type 1 ($10^{16}$ W) and Type 2 ($10^{26}$ W) civilizations of different assumed population sizes. Per-capita power P is total power divided by population size, F is annual fertility in births per female per year, and the required lifespan is $L = 2/F$.

| Civilization | Population size | Per-capita power P (W) | Fertility F (births per female per year) | Required lifespan L (years) |
| --- | --- | --- | --- | --- |
| Type 1 | 1 million | $10^{10}$ | $1.7 \times 10^{-4}$ | 12,000 |
| Type 1 | 100 million | $10^{8}$ | $1.1 \times 10^{-3}$ | 1,758 |
| Type 1 | 1 billion | $10^{7}$ | $3.0 \times 10^{-3}$ | 673 |
| Type 1 | 10 billion | $10^{6}$ | $7.8 \times 10^{-3}$ | 258 |
| Type 1 | 100 billion | $10^{5}$ | $2.0 \times 10^{-2}$ | 99 |
| Type 2 | 1 million | $10^{20}$ | $1.1 \times 10^{-8}$ | 180 million |
| Type 2 | 100 million | $10^{18}$ | $7.7 \times 10^{-8}$ | 26 million |
| Type 2 | 1 billion | $10^{17}$ | $2.0 \times 10^{-7}$ | 9.9 million |
| Type 2 | 10 billion | $10^{16}$ | $5.3 \times 10^{-7}$ | 3.8 million |
| Type 2 | 100 billion | $10^{15}$ | $1.4 \times 10^{-6}$ | 1.5 million |

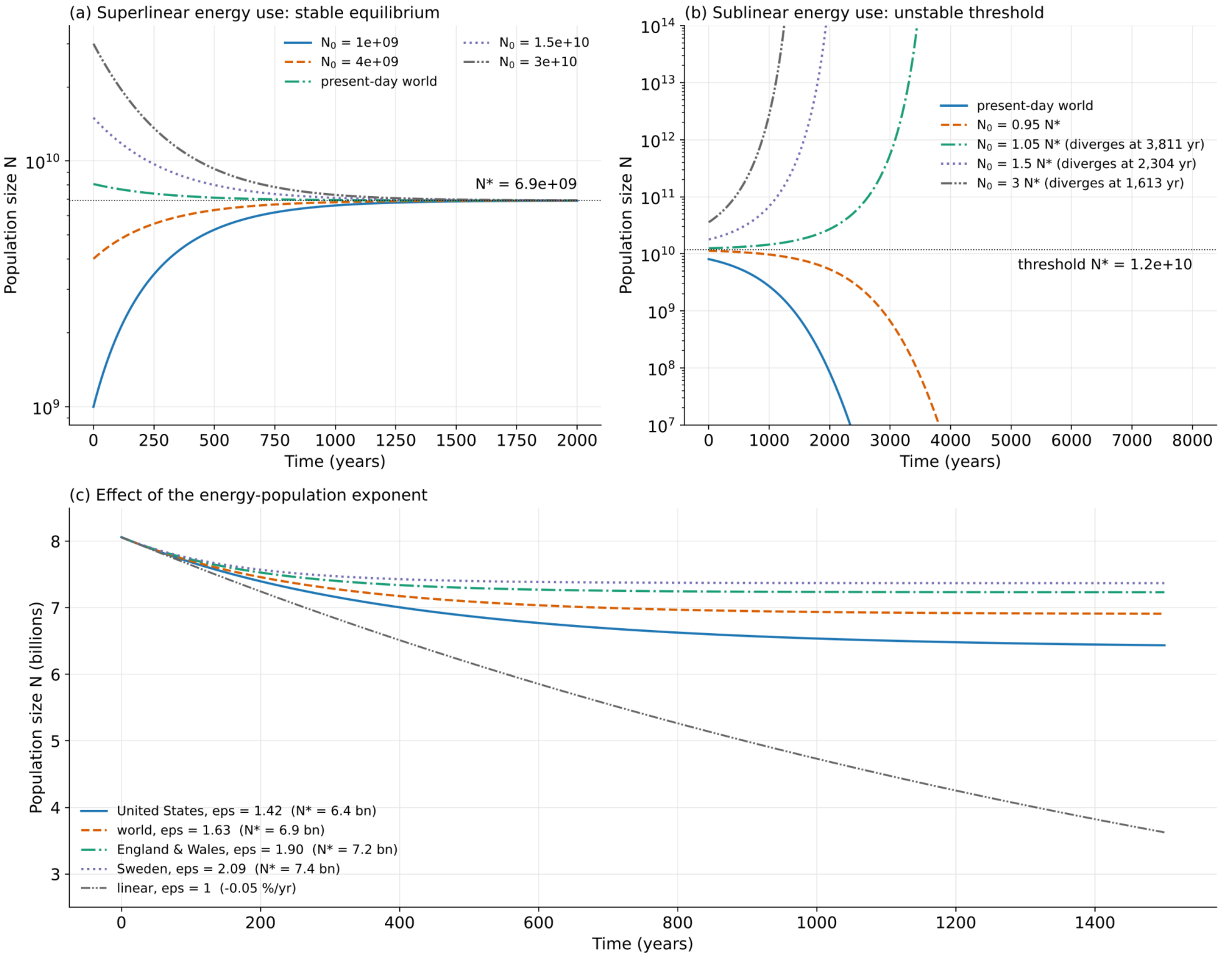



**Figure S1.** The baseline population settles at a stable equilibrium only when energy use is superlinear in population size. All panels use the baseline parameter values and a lifespan of 73 years. (a) Superlinear energy use ($\varepsilon = 1.63$): from any starting size the population approaches a stable equilibrium $N^* = 6.9 \times 10^9$. Initial sizes 1, 4, 8.06 (present-day world), 15 and 30 billion. (b) Sublinear energy use ($\varepsilon = 0.75$, cross-country value): $N^* = 1.2 \times 10^{10}$ is an unstable threshold. Populations below it decline towards extinction; populations above it diverge in finite time. Dotted line: $N^*$. (c) Projections from the present-day world for the empirical values of $\varepsilon$ reported by DeLong & Burger (12); for $\varepsilon = 1$ there is no equilibrium and the population declines exponentially.

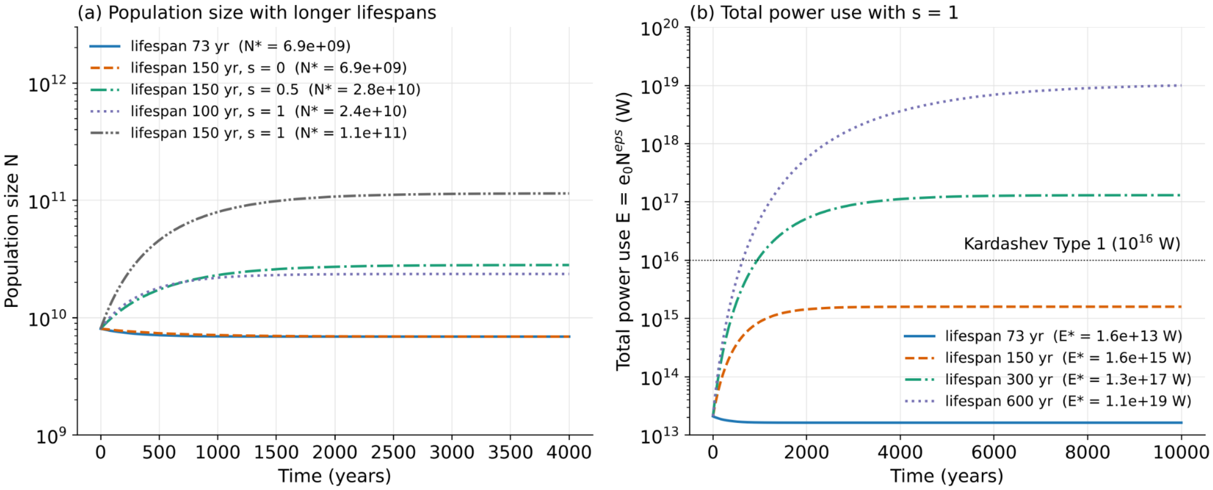


**Figure S2.** Lengthening lifespan raises the equilibrium population only when the reproductive span scales with it ($s > 0$). Additional time series for the model variant. (a) Population size for today’s lifespan of 73 years, a lifespan of 150 years with $s = 0$, 0.5 and 1, and a lifespan of 100 years with $s = 1$. (b) Total power use with $s = 1$ for lifespans of 73, 150, 300 and 600 years. Dotted line: Kardashev Type 1 ($10^{16}$ W).

15. Statistics Bureau of Japan, “2025 Population Census of Japan: Preliminary counts” (Ministry of Internal Affairs and Communications, 2026).

16. Institut national de la statistique et des études économiques (INSEE), “Bilan démographique 2025” (INSEE Première, 2026).

17. United Nations, Department of Economic and Social Affairs, Population Division, *World Population Prospects: The 2006 Revision, Volume III: Analytical Report* (ST/ESA/SER.A/263, United Nations, 2008).
